# Development of a 3D human neuro-cutaneous co-culture model integrating iPSC-derived sensory-like neurons and keratinocytes

**DOI:** 10.64898/2026.12.04.771384

**Authors:** Vijay Medala, Franziska Karl-Schöller, Julia Metzenroth, Maximiliane Wußmann, Florian Groeber-Becker, Nurcan Üçeyler

## Abstract

Interactions between peripheral sensory neurons and epidermal keratinocytes contribute to cutaneous sensory signaling and investigating these interactions requires *in vitro* models that preserve their spatial organization within a three-dimensional (3D) tissue environment. In this study, we aimed to establish a 3D neuro-cutaneous co-culture model combining human induced pluripotent stem cell-derived sensory-like neurons (iSN) with primary human epidermal keratinocytes.

To establish suitable co-culture conditions, we evaluated the compatibility of different epidermal culture media with neuronal maintenance and epidermal development. Neuronal maturation (NM) medium supported favorable neuronal morphology and expression of neuronal markers, whereas E3 medium promoted the most consistent epidermal stratification. A 1:1 mixture of NM and E3 medium provided a compromise between the requirements of both cell populations and was selected for subsequent co-culture experiments. The resulting models were maintained under air-liquid interface (ALI) conditions for three weeks and characterized using immunofluorescence and whole-mount imaging.

Immunofluorescence analysis demonstrated the coexistence of neuronal and epidermal compartments, with neuronal cell bodies predominantly localized beneath the epidermal layer and peripherin-(PRPH)-positive neuronal processes extending towards and into the epidermis. Whole-mount imaging further revealed neuronal fibers traversing the cytokeratin 14-(CKT14)-positive keratinocyte layer and closely associating with individual keratinocytes. Although neuronal processes were maintained throughout the co-culture period, epidermal stratification remained variable, and functional neuronal-epidermal communication was not assessed.

In conclusion, we established a human 3D neuro-cutaneous co-culture model that supports the structural association of iPSC-derived sensory neurons with primary epidermal keratinocytes. This model provides a foundation for further development of human in vitro systems to investigate the structural and functional interactions between peripheral sensory neurons and epidermal cells.

## Introduction

The skin is a densely innervated organ that serves as an interface between the external environment and the somatosensory nervous system. Peripheral sensory neurons, whose cell bodies are located in the dorsal root ganglia (DRG), extend their nerve endings into the skin. In particular, thinly myelinated Aδ fibers and unmyelinated C fibers innervate the epidermis, where their free nerve endings come into close proximity with keratinocytes, the predominant cell type of the epidermis^2–4^. This anatomical arrangement provides a basis for communication between sensory nerve fibers and epidermal cells.

Beyond their structural role in maintaining the epidermal barrier, keratinocytes actively participate in cutaneous sensory signaling^3–5^. They release neuroactive mediators such as adenosine triphosphate (ATP), which can activate purinergic receptors on sensory neurons and contribute to nociceptive signaling^6–8^. Furthermore, studies have identified close, synaptic-like contacts between keratinocytes and cutaneous nerve fibers, supporting the concept of active neuro-cutaneous communication^3^. These findings highlight the importance of investigating sensory neurons and keratinocytes within a shared tissue environment. Three-dimensional (3D) neuro-cutaneous co-culture models offer a more representative environment for studying these interactions than conventional 2D cultures, as they reproduce important features of epidermal stratification and keratinocyte differentiation^9,10^. Several innervated skin models have demonstrated the feasibility of incorporating sensory neurons into reconstructed skin tissues^11–13^. Human induced pluripotent stem cells (iPSCs) can be differentiated into iPSC-derived sensory-like neurons (iSN) with characteristics relevant to peripheral sensory function^14–16^. Combining these neurons with human keratinocytes could therefore provide a platform for studying the mechanisms underlying neuro-cutaneous interactions.

Establishing such a model requires culture conditions that support both neuronal maintenance and epidermal development, despite the distinct requirements of these cell types. In this study, we aimed to establish a 3D neuro-cutaneous co-culture model by incorporating iSN with epidermis. We optimized culture conditions to support neuronal maintenance alongside keratinocyte stratification and differentiation, and subsequently characterized the co-culture model using immunofluorescence imaging.

## Methods

### Stem cell culture

iPSCs derived from a previously characterized healthy male donor^15^ were used in this study. Cryopreserved iPSCs were thawed in Dulbecco’s modified Eagle medium/Nutrient Mixture F-12 (DMEM/F-12; Gibco, Waltham, MA, USA) and centrifuged at 300 x *g* for 3 min at room temperature (RT). The cell pellet was resuspended in StemMACS™ PSC-Brew XF, human (PSC medium, Miltenyi Biotec, Bergisch Gladbach, Germany), supplemented with 10 µM Y-27632 (Miltenyi Biotec, Bergisch Gladbach, Germany), 100 U/mL penicillin/streptomycin (Gibco, Waltham, MA, USA) and seeded onto Matrigel-coated six-well plates (Corning, Corning, NY, USA).

Cells were maintained at 37°C in a humidified atmosphere containing 5% CO_2_ until approximately 80% confluence. For passaging, cells were washed with Dulbecco’s phosphate-buffered saline (PBS; Sigma-Aldrich, St. Louis, MO, USA) and incubated with 2 mM EDTA (Invitrogen, Waltham, MA, USA), prepared in PBS, for 3– 5 min at RT to facilitate cell detachment. The detached cells were collected by centrifugation, resuspended in PSC medium supplemented with 10 µM Y-27632, and reseeded. The medium was replaced the following day to remove Y-27632. Routine medium changes were performed every 1–2 days. Before neuronal differentiation, iPSCs were passaged at least twice following thawing and before starting a differentiation.

### Neuronal differentiation

iSN were differentiated from a healthy control iPSC line according to a previously described protocol^15^. Briefly, iPSCs at 80–90% confluence were dissociated into a single-cell suspension using Accutase (Gibco, Waltham, MA, USA). A total of 1.125 x 10 cells were seeded per well in growth factor-reduced Matrigel-coated six-well plates (Corning, Corning, NY, USA) in 2 mL PSC medium supplemented with Y-27632. On day −1, the medium was replaced with fresh PSC medium without Y-27632.

Differentiation was initiated on day 0 by replacing the iPSC medium with knockout serum replacement (KSR) medium consisting of KnockOut DMEM/F12, 2 mM GlutaMAX, 15% KnockOut Serum Replacement, 100 µM 2-mercaptoethanol, 0.1 mM minimum essential medium non-essential amino acids, and 100 U/mL penicillin/streptomycin (all Thermo Fisher Scientific, Waltham, MA, USA). The medium was supplemented with 0.1 µM LDN-193189 (STEMCELL Technologies, Vancouver, Canada) and 10 µM SB-431542 (Miltenyi Biotec, Bergisch Gladbach, Germany). From day 2, the medium was additionally supplemented with 3 µM CHIR-99021 (Axon Medchem, Groningen, the Netherlands), 10 µM DAPT, and 10 µM SU-5402 (both Sigma-Aldrich, St. Louis, MO, USA). From day 6 onward, supplementation was limited to CHIR-99021, DAPT, and SU-5402.

From day 4, KSR medium was progressively replaced with neuronal maturation (NM) medium in 25% increments every other day. The transition comprised 25%, 50%, and 75% NM medium on days 4, 6, and 8, respectively, followed by complete replacement with NM medium on day 10. The medium was changed daily, with its composition adjusted every two days according to the differentiation schedule described elsewhere^15^.

NM medium consisted of N2B27 basal medium comprising DMEM/F12 GlutaMAX, 1 x B-27 Plus Supplement, 1 x N-2 Supplement, and 100 U/mL penicillin/streptomycin (all Thermo Fisher Scientific), supplemented with 20 ng/mL brain-derived neurotrophic factor (BDNF), 20 ng/mL glial cell line-derived neurotrophic factor (GDNF), 20 ng/mL nerve growth factor beta (NGF-β; all Peprotech, Rocky Hill, NJ, USA), and 200 ng/mL ascorbic acid (Sigma-Aldrich).

On day 10, iSN were detached using TrypLE Express (Gibco) for 8–15 min. Following enzyme dilution or neutralization and centrifugation, the cell pellet was resuspended in NM medium supplemented with 10 µM Y-27632. The cell suspension from one well of a six-well plate was divided equally among 3-4 cell culture inserts (24-well, polycarbonate, 0.4-µm pore, BRAND GMBH + CO KG, Wertheim, Germany) for 3D co-culture models, eight coverslips for immunocytochemistry (ICC), or two wells of a six-well plate for RNA extraction, as appropriate for the downstream application. All culture surfaces were coated with Matrigel and incubated in an incubator for approximately 30 min before seeding. After 24 h, the medium was replaced with NM medium without Y-27632.

Two days after seeding, cells were treated with 2 µg/mL mitomycin C (Abcam, Cambridge, UK), diluted in NM medium, for 2 h to inhibit the proliferation of non-neuronal cells. Following treatment, the medium was removed and replaced with fresh NM medium.

### Neuronal monoculture

Neuronal monocultures (Fig. 1A and 1B) were maintained on Matrigel-coated coverslips in the following conditions i) NM medium with infrequent medium changes, ii) NM medium with three changes per week, iii) 1:1 mixture of NM medium and E3 medium with three changes per week and iv) E3 medium supplemented with BDNF, GDNF, and β-NGF (20 ng/mL each) with three changes per week. These cultures were maintained for three weeks.

**Figure 1.**
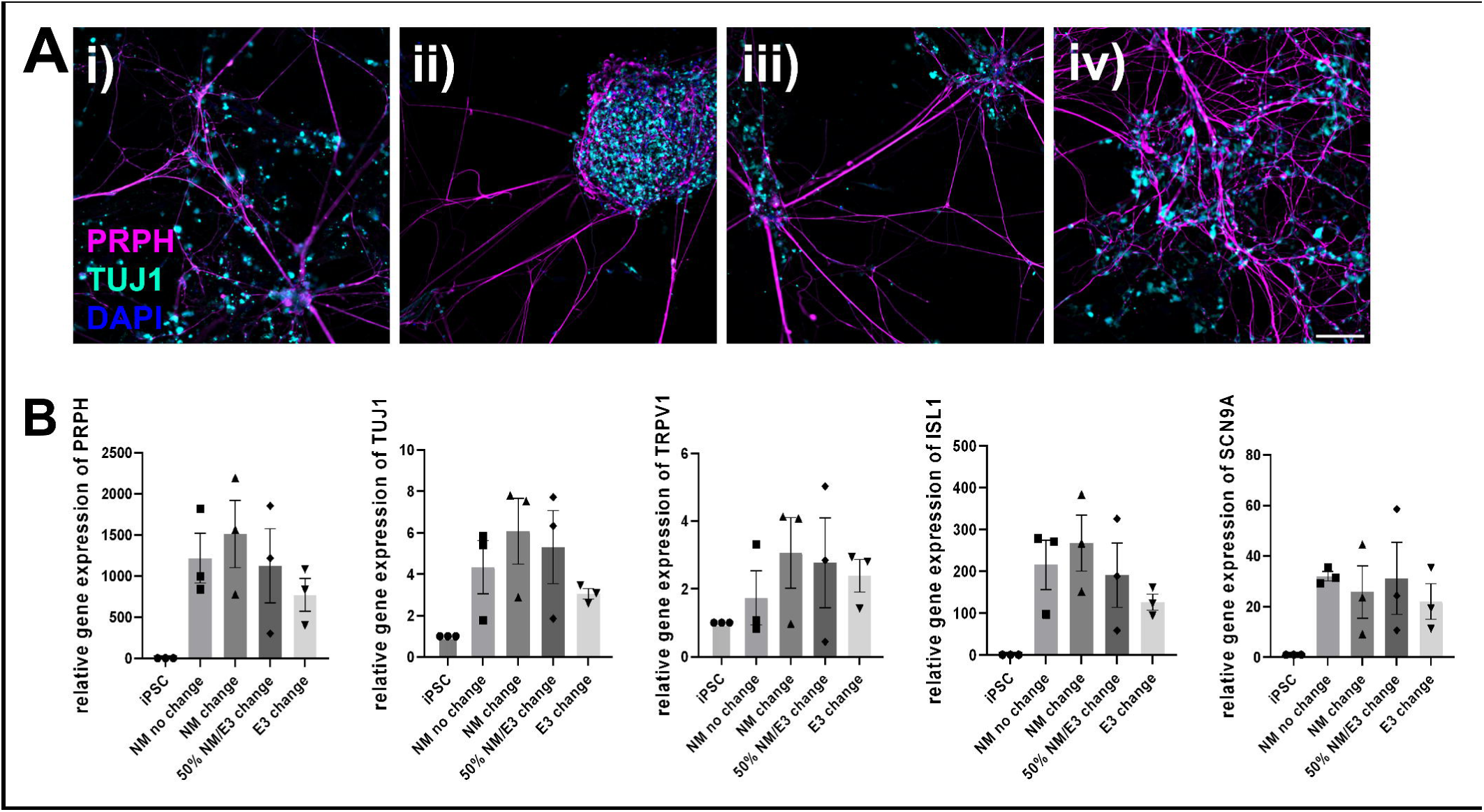
Optimization of culture medium conditions for iPSC-derived iSN. (A) Representative immunofluorescence images of iSN cultured under four medium conditions: (i) NM medium without routine medium changes, (ii) NM medium with changes (iii) a 1:1 mixture of NM and E3 media with changes (iv) E3 medium with changes. PRPH (magenta), TUJ1 (cyan), and nuclei (DAPI) are shown. Scale bar: 100 µm. (B) qPCR analysis of neuronal marker gene expression under the same conditions. Data represent n=3 independent differentiations. No statistical comparisons were performed due to the presence of non-neuronal cells, which may have confounded the comparison of neuronal marker expression between culture conditions. Abbreviations: DAPI: 4′,6-diamidino-2-phenylindole, iPSC: induced pluripotent stem cells, iSN: iPSC-derived sensory-like neurons, ISL1: Islet 1, NM: neuronal maturation medium, PRPH: peripherin, SCN9A: sodium voltage-gated channel alpha subunit 9, TRPV1: transient receptor potential cation channel subfamily V member 1, TUJ1: βIII-tubulin.

### Immunocytochemistry

iSN treated with different media conditions (Fig. 1A) were fixed in 4% PFA for 15 min before washing thrice with PBS. Coverslips were blocked for one hour in ICC BS consisting of PBS with 10% bovine serum albumin and 0.3% Triton-X 100 (Sigma Aldrich, St. Louis, MO, USA), incubated with primary antibodies (supplementary Table 1) in ICC BS overnight at 4°C, washed, and incubated with secondary antibodies (supplementary Table 1) in ICC BS for 1 hour at RT the next day. Before mounting, iSN were washed with PBS and incubated with DAPI and mounted using Aqua-Poly/Mount (Polysciences, Warrington, PA, USA).

### RNA extraction and quantitative real time PCR

Neuronal monocultures (Fig. 1B) cultured in different medium conditions for three weeks were lysed in Qiazol (Qiagen, Hilden, Germany) for RNA extraction. RNA was isolated using the miRNeasy mini kit (Qiagen, Hilden, Germany) and RNA concentrations were measured with a Nanodrop (Thermo Fisher Scientific, Waltham, MA, USA). For cDNA synthesis, 250 ng RNA was diluted in nuclease-free water and incubated with random hexamers (Thermo Fisher Scientific, Waltham, MA, USA) at 85°C for 3 min. During the incubation, the mastermix for the reverse transcription, consisting of 10X PCR-Buffer, MgCl_2_, dNTP Mix, RNase inhibitor, multiscribe reverse transcriptase, and oligo dT (supplementary Table 2), was prepared to a volume of 62.2 μL per sample. Mastermix was added to each sample on ice, and cDNA synthesis was carried out in a Peqstar thermocycler under the following conditions: annealing for 10 min at 25°C, elongation for 60 min at 48°C, and inactivation for 5 min at 95°C. Afterwards, quantitative real-time PCR (qPCR) was performed using gene-specific TaqMan primers (supplementary Table 3). PCR mastermix, consisting of Fast Advanced Master Mix, GAPDH primers for endogenous control, nuclease-free water, and gene-specific primers (Thermo Fisher Scientific, Waltham, MA, USA), was prepared to a volume of 6.5 μL per well of a 96-well plate. For each sample, 8.75 ng cDNA per well were added to three wells to create triplicate measurements. 96-well plates were sealed and run in a QuantStudio thermocycler (Applied Biosystems, Waltham, MA, USA). In the holding stage, samples were heated for 2 min first to 50°C, then to 95°C. For the polymerase chain reaction, 40 cycles of 95°C for 3 seconds, followed by 30 seconds at 60°C were run. Data was analyzed using the ΔΔCt method with the QuantStudio3 software. Gene expression levels of iSN treated with different medium conditions were compared to iPSCs and visualized using GraphPad Prism v.10.0.0 (GraphPad Software, Boston, MA, USA).

### Keratinocyte culture

Primary human epidermal keratinocytes isolated from foreskin biopsies of healthy juvenile donors according to a previously published protocol^17^ and were used to generate 3D co-culture models. Cryopreserved keratinocytes were thawed in DMEM/F-12, centrifuged at 300 x g for 5 min at RT, resuspended in EpiLife medium (E2 medium, Gibco, Waltham, MA, USA) supplemented with 100 U/mL penicillin/streptomycin, 1.44 mM calcium chloride (Sigma-Aldrich, St. Louis, MO, USA) and seeded into T25 or T75 cell culture flasks.

Cells were maintained at 37°C in a humidified atmosphere containing 5% CO_2_, with medium changes every 2–3 days, until they reached 90–95% confluence. For subsequent experiments, keratinocytes were washed with PBS detached using TrypLE, centrifuged, resuspended in E2 medium, and counted before seeding into cell culture inserts.

### 3D epidermal model generation

For the generation of 3D epidermal models (Fig. 2) Juvenile keratinocytes at passage two were harvested, counted, centrifuged at 300 x g, resuspended in E2 medium, and seeded onto each insert at a density of 3.5 x 10 cells. After 3 h of incubation, E2 medium was added to the outside of the inserts. After 48 h, the epidermis models were raised to an air-liquid interface ^1^ where the medium was present only outside the inserts allowing the surface of epidermis models to be exposed to air for the stratification of epidermis. From ALI onwards, three different medium conditions were used (A) E3 medium, (B) a 1:1 mixture of NM medium and E3 medium and (C) E3 medium supplemented with BDNF, GDNF and β-NGF (20 ng/mL each). E3 medium consisted of E2 medium further supplemented with L-ascorbic acid 2-phosphate (Sigma-Aldrich, St. Louis, MO, USA) and Human FGF-7 (KGF, Peprotech, Rocky Hill, NJ, USA). Models were cultured under these conditions for three weeks, with medium changes three times per week.

**Figure 2.**
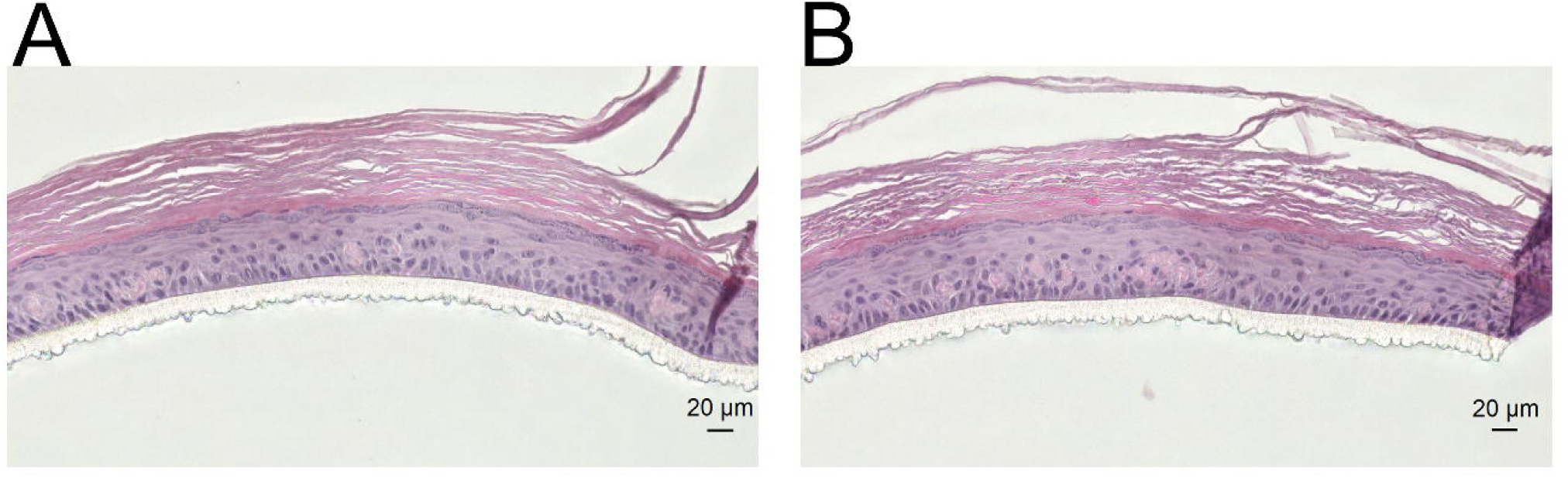
Evaluation of medium conditions for 3D epidermal model formation. Representative H&E stained sections of 3D epidermal models cultured in (A) E3 medium and (B) a 1:1 mixture of NM medium and E3 medium. Scale bar: 20 µm. Abbreviations: H&E: hematoxylin and eosin, NM: neuronal maturation medium. (n= 3 independent experiments with at least 3 replicates per condition)

### 3D co-culture model generation and culture

Differentiated neurons from one well of a six-well plate were distributed evenly across three to four Matrigel-coated cell culture inserts or coverslips and maintained in NM medium for 1 week. Juvenile keratinocytes at passage two were harvested, counted, centrifuged at 300 x g, resuspended in E2 medium, and seeded onto each insert at a density of 3.5 x 10 cells. After 3 h of incubation, E2 medium supplemented with neuronal growth factors (BDNF, GDNF, β-NGF) (E2+NF) was added to the outside of the inserts. After 48 h, the 3D co-culture models were raised to ALI where the medium was present only outside the inserts allowing the surface of 3D co-culture models to be exposed to air for the stratification of epidermis. From ALI onwards, 50% NM medium + 50% E3 medium was used. 3D co-cultures were cultured under these conditions for three weeks, with medium changes three times per week. As a non-innervated control, epidermis models without neurons were cultured in E3 medium in parallel.

After 21 days of ALI culture, 3D co-culture models were fixed in 4% paraformaldehyde (PFA, Thermo Fisher Scientific, Waltham, MA, USA) for 2–3 h and washed in PBS overnight. The models were then cut in half, embedded in Tissue-Tek (Sakura Finetek Europe, Alphen aan den Rijn, The Netherlands), and frozen using 2-methylbutane (Carl Roth, Karlsruhe, Germany) cooled with liquid nitrogen. Frozen models were cryosectioned at a thickness of 20 µm, and sections were stored at −20°C until further analysis.

### Immunohistochemistry and imaging

Cryosections from 3D co-culture models were equilibrated to RT before immunolabelling. For immunohistochemistry (IHC), sections were blocked for 1 h in blocking solution PBS supplemented with 10% fetal calf serum (FCS; Biochrom AG, Berlin, Germany) and 0.1% saponin (Sigma-Aldrich, St. Louis, MO, USA). Sections were incubated with primary antibodies diluted in BS overnight at 4°C in a humidified chamber. The following day, sections were washed with PBS and incubated with secondary antibodies diluted in BS for 1 h before mounting in VECTASHIELD mounting medium without DAPI (Vector laboratories, Newark, CA, USA). For histological analysis, cryosections were additionally fixed in acetone for 10 min before haematoxylin and eosin (H&E) staining.

For whole-mount immunostaining, fixed 3D co-culture models were incubated with the respective primary antibodies diluted in BS overnight at RT with gentle shaking. The following day, models were washed three times with PBS for 10 min per wash with gentle shaking and incubated with secondary antibodies for 6 h. Samples were then washed three times with PBS, incubated with DAPI for 10 min, and washed again before imaging.

Images were acquired using a Leica DMi8 Thunder microscope (Leica Microsystems, Wetzlar, Germany). Brightfield imaging and fluorescence excitation at 405, 480, 545, and 620 nm were used as appropriate for the fluorophores. Fiji^18^ (ImageJ) was used to adjust brightness, select regions of interest (ROIs), and add scale bars.

## Results

### Optimization of culture medium conditions for iPSC-derived sensory neurons

To establish culture conditions suitable for the subsequent 3D co-culture model, we first evaluated the compatibility of epidermal culture medium with iSN. As keratinocyte growth and differentiation require EpiLife-based medium supplemented with factors including elevated calcium, keratinocyte growth factor, and ascorbate-2-phosphate, we sought to determine how exposure to these conditions would affect neuronal maintenance.

Neuronal cells remained detectable under all four conditions. Cultures maintained in NM medium (Fig. 1A (i & ii)) and 1:1 mixture of NM medium and E3 medium (Fig. 1A (iii)) showed more favourable neuronal morphology while cultures maintained in 100% E3 medium supplemented with BDNF, GDNF, and β-NGF exhibited the poorest neuronal culture outcome and contained a population of non-neuronal cells (Fig. 1A (iv)).

To complement the morphological assessment, we analyzed the expression of selected neuronal markers such as PRPH, βIII-tubulin (TUJ1), transient receptor potential cation channel subfamily V member 1 (TRPV1), islet-1, and sodium voltage-gated channel alpha subunit 9 (SCN9A) by qPCR after four weeks of culture under the same four medium conditions (Fig. 1B). Across the three independent differentiations, neuronal marker expression was generally highest in cultures maintained in NM without routine medium changes. Expression was modestly reduced in cultures maintained in the 1:1 mixture of NM and E3 medium, whereas cultures maintained in 100% E3 medium showed a generally less favourable expression profile.

Based on morphological and gene expression findings, a 1:1 mixture of NM and E3 medium was selected as a compromise for subsequent co-culture experiments.

### Optimization of culture conditions for 3D epidermal model formation

Having identified a medium composition that provided a compromise for maintaining iSN, we next evaluated its suitability for 3D epidermal model formation. Histological examination of H&E-stained sections revealed differences in epidermal morphology between the three culture conditions (Fig. 2). E3 medium supported the most consistent epidermal morphology (Fig. 2A), with nine of ten models displaying the desired morphology across three independent experiments, the 1:1 mixture of NM and E3 medium produced an intermediate outcome (Fig. 2B), with approximately five of ten models exhibiting acceptable stratification. In contrast, none of the ten models cultured in the same E3 formulation supplemented with BDNF, GDNF, and β-NGF displayed the desired morphology. These models failed to develop sufficient stratification, preventing reliable sectioning and H&E staining, as the tissue sections detached and floated away.

These observations indicated that E3 medium alone supported the most consistent epidermal development, whereas supplementation with neuronal growth factors was associated with poorer epidermal morphology under the conditions tested. Although the 1:1 mixture of neuronal maturation medium and E3 medium resulted in less consistent epidermal stratification, it provided a practical compromise between epidermal development and the medium requirements of the neuronal component. This formulation was therefore selected for subsequent 3D neuro-cutaneous co-culture experiments.

### Establishment and structural characterization of 3D neuro-cutaneous co-culture model

Following the optimization of culture conditions, we established a 3D neuro-cutaneous co-culture model by sequentially combining iSN and keratinocytes within a culture insert (Fig. 3A). Neurons were first cultured on the insert membrane for one week, followed by the introduction of keratinocytes onto the neuronal layer. The co-culture was subsequently maintained under ALI conditions for three weeks to support the development of the epidermal compartment while preserving the underlying neuronal network.

**Figure 3.**
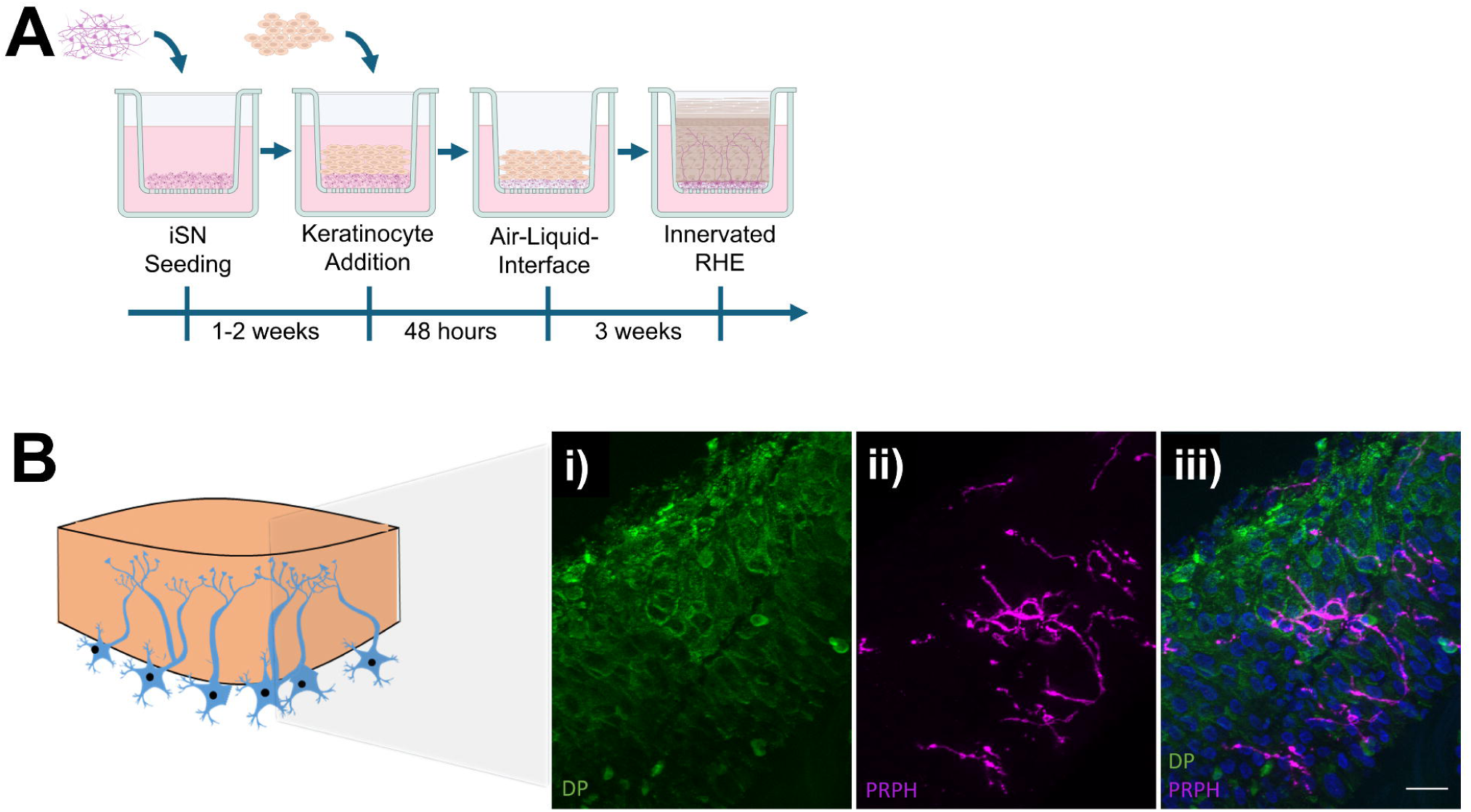
Generation and structural characterization of a 3D neuro-cutaneous co-culture model. (A) Schematic of the co-culture workflow, including neuronal seeding, keratinocyte addition and subsequent ALI culture. (B) Representative immunofluorescence images of the co-culture after three weeks of ALI culture, showing desmoplakin (green), PRPH (magenta) and DAPI-stained nuclei (blue). The dashed white line indicates the insert membrane. Scale bar: 25 µm. Abbreviations: ALI: Air-liquid interface, BM: Basal membrane, DAPI: 4′,6-diamidino-2-phenylindole, DP: desmoplakin, PRPH: peripherin, SC: stratum corneum.

We next examined the structural organization of the resulting 3D co-culture model. Immunofluorescence analysis demonstrated the presence of both neuronal and epidermal compartments after three weeks of ALI culture (Fig. 3B). Desmoplakin (DP) immunolabeling identified the epidermal compartment (Fig. 3B (i)) while PRPH staining revealed the neuronal compartment (Fig. 3B (ii)). Neuronal cell bodies were predominantly located beneath the epidermal layer, with PRPH-positive neuronal processes extending towards and into the epidermal compartment (Fig. 3B (iii)).

Neuronal processes remained abundant and well preserved following three weeks of co-culture, indicating that the selected culture conditions supported their maintenance alongside the developing epidermal tissue. However, epidermal organization and stratification varied between regions and did not consistently resemble a fully stratified epidermis.

Together, these findings demonstrate the coexistence of neuronal and epidermal compartments within a shared 3D culture environment.

### Sensory neuronal fibers traverse the keratinocyte layer in 3D co-culture models

Whole-mount immunostaining of the 3D neuro-cutaneous co-culture models revealed a spatial association between sensory neuronal fibers and the epidermal layers (Fig. 4A). PRPH-positive neuronal fibers extended into and traversed the CKT14-positive epidermal layer, entering the epidermis at one location and emerging at another. This axonal trajectory was clearly resolved in the z-stack visualisation, which demonstrated the passage of neuronal fibers through the keratinocyte-containing epidermal layers (Supplementary Video 1). Higher-magnification imaging of the same region revealed neuronal fibers closely apposed to and wrapping around CKT14-positive keratinocytes (Fig. 4B), resembling the close spatial association between sensory nerve fibers and keratinocytes observed in human skin.

**Figure 4.**
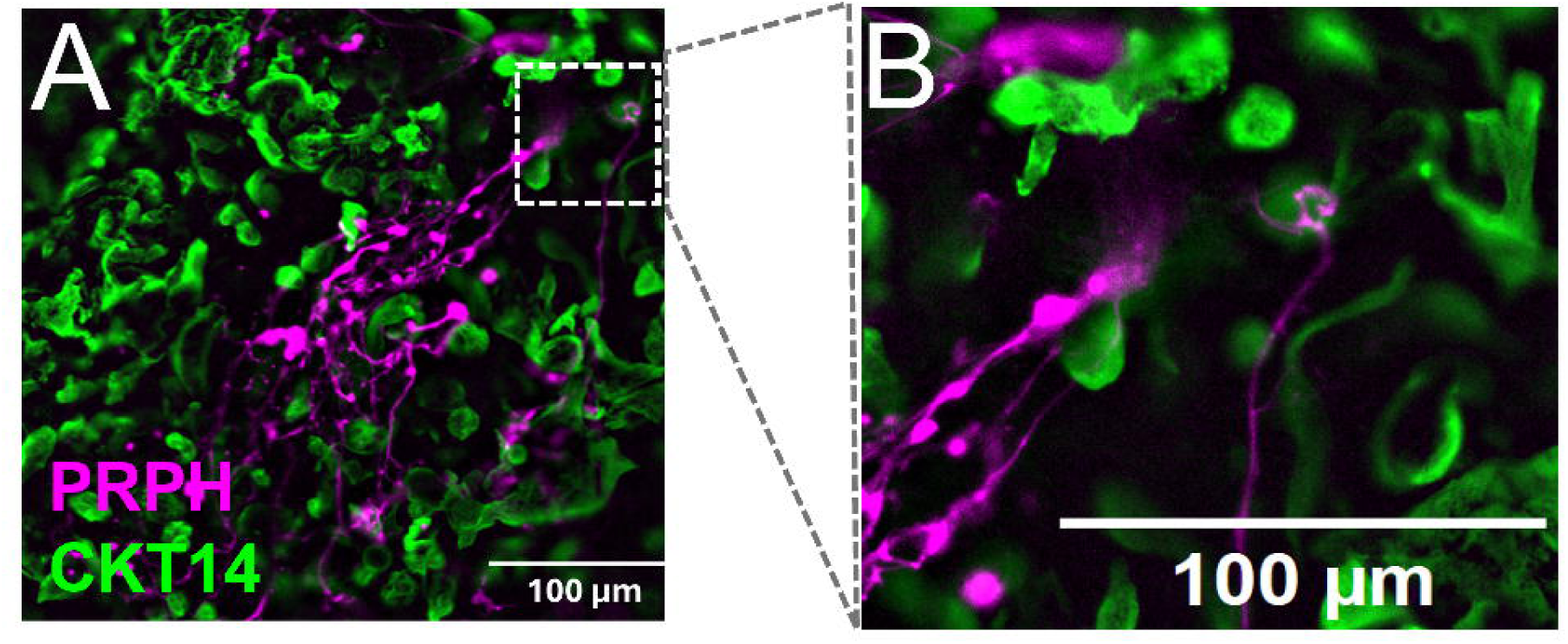
Sensory neuronal fibers traverse the keratinocyte layer in 3D co-culture models. (A) Whole-mount immunostaining of 3D co-culture models showing PRPH-positive sensory neuronal fibers (magenta) and CKT14-positive keratinocytes (green). Abbreviations: CKT14: cytokeratin 14, PRPH: peripherin. Scale bar: 100 μm.

## Discussion

In this study, we have established a 3D neuro-cutaneous co-culture model combining iSN with primary human epidermal keratinocytes. A central challenge in developing this model was identifying culture conditions that accommodate the distinct requirements of neuronal survival and epidermal development. Our results demonstrate that neuronal processes can be maintained alongside an epidermal compartment for three weeks under ALI conditions. This provides a basis for investigating the structural relationship between iSN and keratinocytes in a shared three-dimensional environment.

The optimization experiments highlighted the different medium requirements of the two cell populations. NM generally supported more favorable iSN morphology and higher expression of sensory neuronal markers, whereas E3 medium promoted the most consistent epidermal morphology. The addition of neuronal growth factors to E3 medium did not improve either outcome under the conditions tested. Instead, this formulation was associated with poorer epidermal morphology and the presence of non-neuronal cells in neuronal monocultures. The 1:1 mixture of NM and E3 was therefore selected as a compromise, although it did not produce the optimal outcome for either compartment individually.

Previous studies have established that keratinocytes actively participate in cutaneous sensory signaling, including via ATP-mediated activation of sensory neurons and synapse-like contacts between the two cell types^3,6^. Several tissue-engineered models have further demonstrated the feasibility of reconstructing cutaneous innervation *in vitro*. These include fibroblast-populated collagen matrices incorporating sensory neurons and keratinocytes^19,20^, as well as reconstructed human skin equivalents containing iSN^13^, primary keratinocytes and fibroblasts, and microfluidic systems that enable spatial compartmentalization of sensory neurons and keratinocytes while supporting epidermal differentiation under ALI conditions^21^. In addition, human keratinocyte–sensory neuron co-culture models have demonstrated neurite ensheathment and potential sites of communication at the neuro-cutaneous interface^4^. More recent studies have further demonstrated the feasibility of investigating neuronal effects on epidermal proliferation and the development of functional innervated skin equivalents^22,23^.

In agreement with these studies, our immunofluorescence analysis demonstrated the presence of neuronal processes extending towards and into the epidermal compartment. Neuronal cell bodies were predominantly located beneath the epidermal layer, while PRPH-positive processes remained abundant after three weeks of co-culture. However, epidermal stratification was variable between regions and did not consistently reproduce a fully organized epidermis. Importantly, the presence of neuronal processes within the epidermal compartment demonstrates structural association but does not, by itself, establish functional innervation or communication between the two cell populations.

Several factors may have contributed to the absence of demonstrated functional innervation in the present model. One important consideration is the absence of additional cell types that support axonal growth and tissue organization. Schwann cells, in particular, have been shown to promote sensory neurite migration by tissue-engineered skin, associate with neuronal processes and support myelin formation^19^. In a subsequent study, iSN formed an extensive neurite network reaching the epidermis when combined with mouse or iPSC-derived Schwann cells^20^. These findings suggest that the absence of Schwann cells in our model may have limited the extent of neuronal integration, although this possibility remains to be experimentally tested. Similarly, the inclusion of dermal fibroblasts and a more representative extracellular matrix may provide additional structural and trophic support for axonal extension. Indeed, previous innervated skin models have incorporated fibroblast-populated collagen or fibrin matrices to support the development of a dermal compartment through which neuronal processes can migrate^13,23^.

The architecture and culture configuration may also influence the establishment of neuronal–epidermal interactions. In our model, neuronal processes were maintained beneath the developing epidermal compartment, but their extension and penetration into the epidermis may have been limited by the physical organization of the culture insert, the distance between the neuronal layer and keratinocytes, or the properties of the intervening matrix. Microfluidic approaches have addressed some of these challenges by spatially separating neuronal cell bodies from keratinocytes while providing defined pathways for axonal extension towards the epidermal compartment^21^. Furthermore, the simultaneous requirements for neuronal maintenance and epidermal differentiation under ALI conditions present a challenge for co-culture medium optimization. The compromise medium selected in our study supported the maintenance of both cell populations, but may not have provided the optimal biochemical environment for neuronal maturation, axonal extension or epidermal stratification.

Several limitations should be considered when evaluating the presented data. The neuronal component was derived from a single healthy control iPSC line, and therefore the reproducibility of the model across independent donor lines remains to be established. In addition, epidermal stratification was variable, indicating that further optimization of the culture conditions may be required to improve tissue organization. Finally, the present study focused on structural characterization and did not assess neuronal activity or functional responses to keratinocyte-derived signals.

Future studies incorporating additional skin resident cell types, particularly Schwann cells and dermal fibroblasts, may improve neuronal integration and the structural organization of the epidermal compartment. Further optimization of the extracellular matrix and culture geometry, including approaches that provide defined pathways for neurite extension, may also facilitate the establishment of a more physiologically relevant neuro-cutaneous interface. Functional readouts, such as calcium imaging or electrophysiological recordings, will be important to determine whether the observed neuronal processes form a functionally responsive neuro-cutaneous interface. Still, this model provides a foundation for further development of human three-dimensional systems to investigate interactions between sensory neurons and epidermal keratinocytes.

---

**Supplementary Video 1. 3D visualization of sensory axons traversing the keratinocyte layer.** Z-stack visualisation of whole-mount immunostaining of the 3D co-culture model, showing PRPH-positive sensory neuronal fibers (magenta) and CKT14-positive keratinocytes (green). Abbreviations; CKT14: cytokeratin 14, PRPH: peripherin. Scale bar: 100 μm

## Funding

This study was funded by the Collaborative Research Center 1158 funded by German Research Foundation (DFG) (N.Ü.: project A10).

## Competing interests

The authors report no competing interests.

## Ethics statement

Our study was approved by the Würzburg Medical Faculty Ethics Committee (#69/20) and ethics committee of the University of Würzburg (approval number 182/10 and 280/18) and conducted according to the Helsinki Declaration. Samples were obtained only after the informed consent of the legal guardian(s).

## Notes

### Competing Interest Statement

The authors have declared no competing interest.

