## Supplementary Table 1 for "Development of a 3D human neuro-cutaneous co-culture model integrating iPSC-derived sensory-like neurons and keratinocytes"

| **Antibody** | **Concentration** | **Company** | **Catalogue Number** |
| --- | --- | --- | --- |
| **Primary antibodies** | | | |
| Peripherin (PRPH), rabbit | 1:250 | Sigma Aldrich, St. Louis, MO, USA | AB1530 |
| Peripherin (PRPH), mouse | 1:250 | Santa Cruz, Dallas, TX, USA | sc-377093 |
| β III tubulin (TUJ1), | 1:200 | Abcam | ab41489 |
| Desmoplakin (DP), guinea pig | 1:200 | Progen | DP-1 |
| Cytokeratin 14 (CKT14), rabbit | 1:500 | Atlas Antibodies, Stockholm, SWE | HPA023040 |
| **Secondary antibodies** | | | |
| AlexaFluo647 Donkey α mouse | 1:250 | Jackson ImmunoResearch, West Grove, PA, USA | 715-605-150 |
| Cy3 Donkey α rabbit | 1:500 | Jackson ImmunoResearch, West Grove, PA, USA | 711-165-152 |
| Cy3 Donkey α guinea pig | 1:200 | Jackson ImmunoResearch, West Grove, PA, USA | 706-165-148 |
| 4′,6-diamidino-2-phenylindole (DAPI) | 1:10000 | Sigma Aldrich, St. Louis, MO, USA | 32670-5MG-F |

**Supplementary Table 1: List of primary and secondary antibodies used**

**Abbreviations;** CKT14: cytokeratin14, DAPI: 4′,6-diamidino-2-phenylindole, DP: desmoplakin, PRPH: peripherin, TUJ1: βIII-tubulin.
