## Supplementary Table 2 for "Development of a 3D human neuro-cutaneous co-culture model integrating iPSC-derived sensory-like neurons and keratinocytes"

**Supplementary Table 2: List of reagents used for cDNA synthesis**

| **Reagent** | **Concentration** | **Company** | **Catalogue Number** |
| --- | --- | --- | --- |
| GeneAmp 10X PCR-Buffer | 1X | Thermo Fisher Scientific, Waltham, MA, USA | N8080130 |
| MgCl^2+^ | 5.5 mM | Thermo Fisher Scientific, Waltham, MA, USA | N8080130 |
| dNTP Mix | 2 mM | Thermo Fisher Scientific, Waltham, MA, USA | 4303441 |
| Random Hexamer | 2.5 μM | Thermo Fisher Scientific, Waltham, MA, USA | N8080127 |
| RNase Inhibitor | 0.4 U/μL | Thermo Fisher Scientific, Waltham, MA, USA | N8080119 |
| Multiscribe Reverse Transcriptase | 3.1 U/μL | Thermo Fisher Scientific, Waltham, MA, USA | 4311235 |

**Abbreviations:** cDNA: complementary deoxyribonucleic acid, dNTP: deoxynucleoside triphosphate, MgCl^2+^: magnesium chloride, PCR: polymerase chain reaction, RNase: ribonuclease.
