## Supplementary Table 1 for "Development of a 3D human neuro-cutaneous co-culture model integrating iPSC-derived sensory-like neurons and keratinocytes"

| **Target** | **Concentration** | **Company** | **Assay ID** |
| --- | --- | --- | --- |
| GAPDH | 1X | Thermo Fisher Scientific, Waltham, MA, USA | Hs02786624_g1 |
| Peripherin | 1X | Thermo Fisher Scientific, Waltham, MA, USA | Hs00196608_m1 |
| TUJ1 | 1X | Thermo Fisher Scientific, Waltham, MA, USA | Hs00801390 _s1 |
| ISL1 | 1X | Thermo Fisher Scientific, Waltham, MA, USA | Hs00158126_m1 |
| TRPV1 | 1X | Thermo Fisher Scientific, Waltham, MA, USA | Hs00218912_m1 |
| SCN9A | 1X | Thermo Fisher Scientific, Waltham, MA, USA | Hs00161567_m1 |

**Supplementary Table 3: List of TaqMan primers used for qPCR**

Abbreviations: GAPDH: Glyceraldehyde 3-phosphate dehydrogenase, ISL1: Islet 1, PRPH: Peripherin, qPCR: quantitative real time polymerase chain reaction, SCN9A: sodium voltage-gated channel alpha subunit 9, TRPV1: transient receptor potential cation channel subfamily V member 1, TUJ1: βIII-tubulin.
